# Evolutionary diversification of the phycoerythrin-I-associated linker facilitates cyanobacterial light adaptation

**DOI:** 10.64898/2026.12.17.775045

**Authors:** Takako Ogawa, Shigeru Kawai, Yuu Hirose, Yukako Hihara

## Abstract

Cyanobacteria of the *Synechococcus*/*Cyanobium* lineage, known as cluster 5, are significant contributors to primary production across diverse aquatic environments. Their worldwide distribution is thought to be facilitated by variation in the composition of the light-harvesting phycobiliproteins that form rod structures of phycobilisomes (PBSs). The phycobiliproteins, such as phycocyanin (PC) and phycoerythrin-I (PE-I), are known to be connected by their respective specific linker proteins. However, we previously found that *cpeC*, which encodes a PE-I-associated linker, is expressed in cluster 5 cyanobacteria whose PBS rods lack PE-I, suggesting a role of CpeC beyond its conventional association with PE-I. Here, we show that, in cluster 5, CpeC acquired the ability to connect PC, which absorbs red light. Comparative genomic analysis of 168 strains indicated that, throughout cluster 5, *cpeC* was retained whereas genes encoding a canonical PC-associated linker were absent. Characterization of PBS isolated from *Cyanobium* sp. NIES-981 demonstrated that CpeC proteins were actually incorporated into PBS with rods consisting solely of PC. The PC-connecting CpeC arose from gene duplication in the specific lineage of cluster 5, known to inhabit coastal waters, where red light predominates. Together, these findings suggest that the functional diversification of CpeC facilitated expansion of cluster 5 cyanobacteria into red-light-dominated waters. We also found evidence that CpeC independently acquired the ability to connect PC in the family Geminocystaceae. Our findings highlight functional diversification of PBS linkers as a mechanism facilitating cyanobacterial adaptation to diverse light environments.

## Introduction

Variation in the pigment composition of light-harvesting machinery enables photosynthetic organisms to adapt to diverse light environments. Cyanobacteria use phycobilisomes (PBSs) as light-harvesting antennae. PBSs are composed of phycobiliproteins, which bind bilin chromophores (Adir et al. 2020). The cyanobacterial lineage known as cluster 5, represented by *Synechococcus* and *Cyanobium* (Wang et al. 2022), exhibits diverse phycobiliprotein composition (Six et al. 2007; Grébert et al. 2022), which is thought to facilitate its adaptation to aquatic environments spanning a wide range of light spectra (Holtrop et al. 2021). For example, cluster 5 cyanobacteria are widely distributed across marine environments, from eutrophic and turbid coastal waters, where red light predominates, to oligotrophic and clear open ocean waters, where blue light predominates (Grébert et al. 2018; Wang et al. 2022), and account for a substantial fraction of marine primary production (Flombaum et al. 2013). Cluster 5 cyanobacteria also inhabit freshwater and brackish environments (Cabello-Yeves et al. 2017; Doré et al. 2022).

Typical cyanobacterial PBSs are hemidiscoidal, with a central core and radiating rods (MacColl 1998; Bryant and Gisriel 2024; Fig. S1). The core is composed of allophycocyanin (APC), whereas phycobiliprotein composition of the rods varies among species. Based on the phycobiliprotein composition of PBS rods, cluster 5 cyanobacteria are classified into three major pigment types (PTs), PT1, PT2, and PT3 (Six et al. 2007; Grébert et al. 2022). PT1 strains possess the simplest rods consisting solely of phycocyanin (PC), which binds the red-light-absorbing phycocyanobilin chromophore. The rods of PT2 strains consist of PC and phycoerythrin-I (PE-I), which binds the green-light-absorbing phycoerythrobilin chromophore. PT3 strains have rods consisting of PC, PE-I and phycoerythrin-II (PE-II), which binds phycoerythrobilin and the blue-light-absorbing phycourobilin chromophore. PTs of cluster 5 are associated with distinct light niches. For instance, red-light-dominated waters are typically dominated by PT1 strains, whereas blue-light-dominated waters harbor PT3 strains (Wood et al. 1998; Stomp et al. 2007; Grébert et al. 2018; Wang et al. 2022).

The assembly of PBS rods with different phycobiliprotein compositions depends on their corresponding linker proteins (Liu et al. 2005; Adir et al. 2020). PBS rod linker proteins include PC-associated linkers (e.g., CpcC), PE-I-associated linkers (e.g., CpeC, CpeD, and CpeE), and PE-II-associated linkers (e.g., MpeC, MpeD, and MpeE) (Liu et al. 2005; Fig. S1). However, we found that, by reanalyzing publicly available metatranscriptomic data, PT1 strains of cluster 5, which dominated in a eutrophic lake, expressed the *cpeC* genes encoding the PE-I-associated rod linker despite lacking PE-I (Ogawa et al. 2026).

Here, we aimed to elucidate the role of CpeC expressed in PT1 strains. Through comparative genomic and biochemical analyses, we found that, in cluster 5, CpeC has acquired the ability to connect PC, enabling the assembly of PC-only PBS rods in the absence of CpcC and possibly facilitating adaptation to red-light-dominated environments. We also found that CpeC independently acquired the ability to connect PC in the family Geminocystaceae. Our findings identify the functional diversification of PBS linker proteins as a driver of phycobiliprotein remodeling that enabled cyanobacterial adaptation to diverse light environments.

## Results

### 1. Cluster 5 cyanobacteria retain CpeC but lack CpcC regardless of the phycobiliprotein composition of their PBS rods

We extracted proteins containing the PBS linker domain (PF00427 in the Pfam database) from the genomes of 168 strains of cluster 5 (Dataset S1). These proteins were clustered together with known PBS linker proteins at 70% sequence identity, allowing 1100 proteins to be identified as PBS linkers in cluster 5. The representative sequences used as references included the following linker types: ApcE (a core-membrane linker); CpcG (a rod-core linker); CpcL (a rod-membrane linker); CpcC (a PC-associated rod linker); CpeC, CpeD, and CpeE (PE-I-associated rod linkers); and MpeC, MpeD, MpeE, MpeF, and MpeG (PE-II-associated rod linkers). The cluster 5 cyanobacteria possess linker proteins belonging to the ApcE, CpcG/L, CpeC, MpeC, MpeD, MpeE, and MpeF/G clades, but not those belonging to the CpeD, CpeE and CpcC clades (Fig. 1). The *cpeD* gene has been reported to be replaced by *mpeD*, which encodes a chimeric linker consisting of a PE-II-associated linker domain (N-terminus) and CpeD domain (C-terminus), in PT2 strains (Six et al. 2005, 2007). The CpeE linkers of cluster 5 formed a distinct clade from the reference CpeE sequences and we designated them CpeE2 (Fig. 1). *cpcC* has been thought to be present in PT1 strains but absent in PT2 and PT3 strains (Six et al. 2007; Grébert et al. 2022). In our phylogenetic analysis, however, all rod linker proteins from PT1 strains previously regarded as CpcC belonged to the CpeC clade (Fig. 1), which clearly indicates the absence of CpcC in cluster 5 (Fig. S2; representatives are shown in Fig. 2). This contrasts with the close relative of cluster 5, *Synechococcus elongatus*, which possesses PBS with rods consisting solely of PC and retains *cpcC* (Fig. 2).

**Figure 1.**
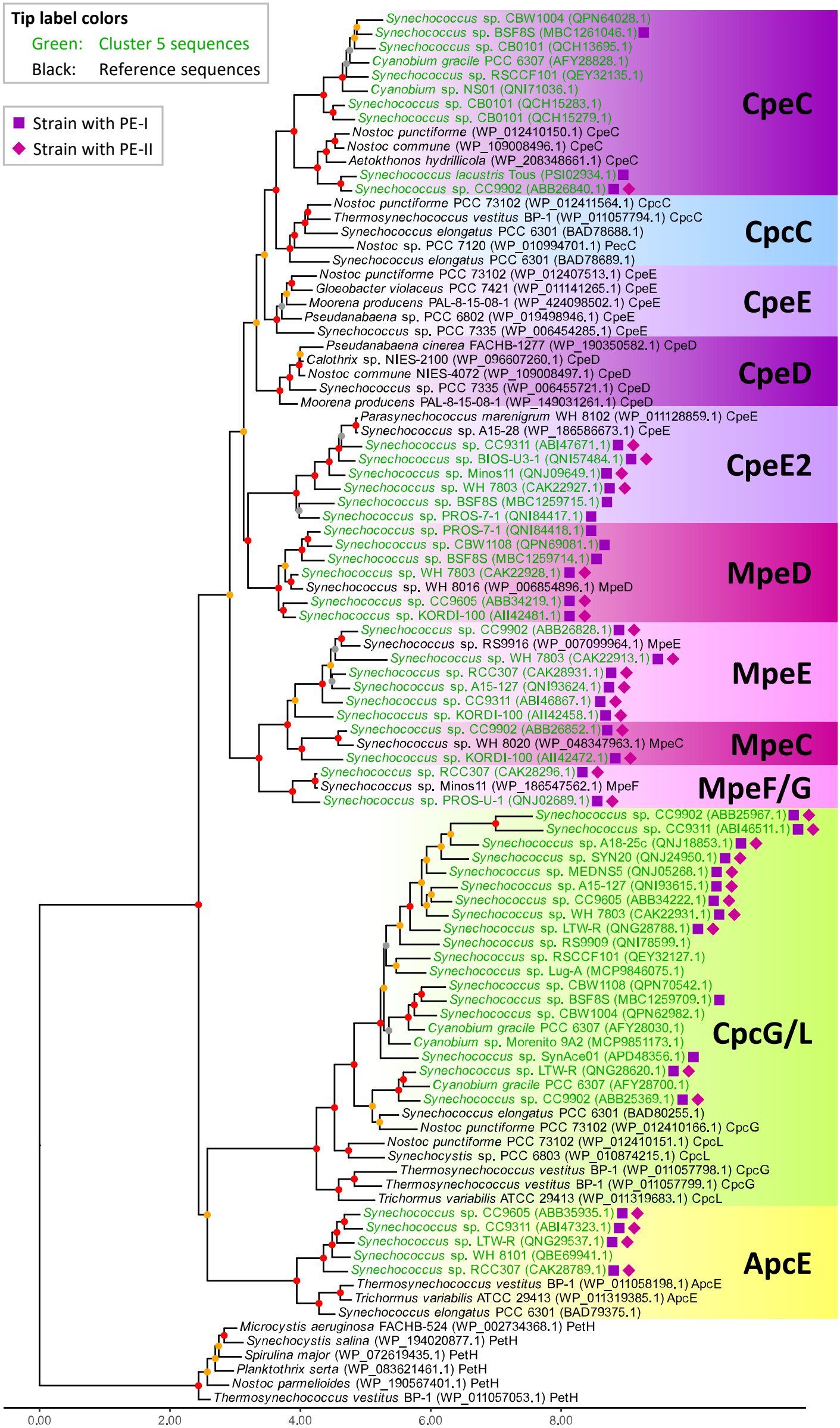
Phylogenetic analysis of PBS linker proteins from cluster 5 cyanobacteria. A maximum-likelihood tree was constructed using the PBS linker protein sequences from the 168 cluster 5 cyanobacterial strains together with the known PBS linker proteins as references. Representative cluster 5 sequences (tip labels in green) and reference sequences (tip labels in black) are shown. The tree was rooted using PetH sequences as the outgroup. Red, orange, and gray dots indicate ultrafast bootstrap support values of >90%, 70-90%, and <70%, respectively. The squares and diamonds to the right of the species name indicate possession of PE-I and PE-II, respectively, in the strain carrying each PBS linker protein.

**Figure 2.**
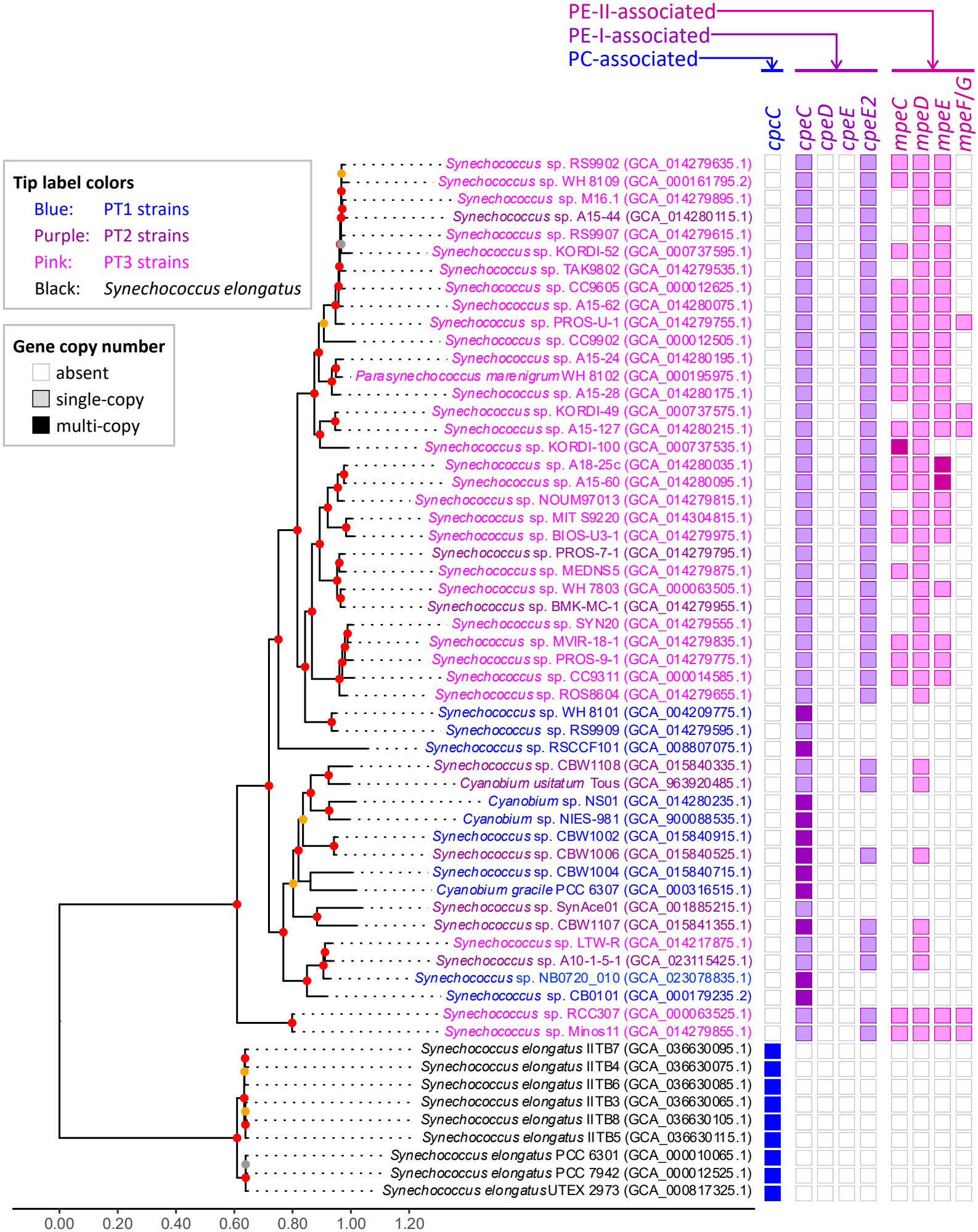
Presence or absence of genes encoding PBS rod linkers in the genomes of cluster 5 cyanobacteria. The species tree of the cluster 5 cyanobacteria with the complete genome assemblies and their close relative *Synechococcus elongatus* was constructed using the maximum-likelihood method by concatenating 400 conserved proteins. Red, orange, and gray dots indicate ultrafast bootstrap support values of >90%, 70-90%, and <70%, respectively. Tip label colors: blue for PT1 strains, purple for PT2 strains, pink for PT3 strains, and black for *Synechococcus elongatus*. The presence (closed squares) or absence (open squares) of PBS rod linker gene is shown to the right of the strain name. Squares with light- and dark-colors indicate possession of single- and multi-copy genes, respectively.

Next, we examined the co-occurrence of the genes encoding phycobiliproteins and their cognate linker proteins in cluster 5 (Fig. S2). Among the examined 168 strains, 91 strains possessed rod linker genes for subunits not encoded in their genomes. As mentioned above, 50 of 53 PT2 strains possessed *mpeD* encoding PE-II associated linker instead of *cpeD*. Furthermore, 41 of 42 PT1 strains possessed *cpeC* encoding PE-I associated linker despite lacking *cpeAB* encoding PE-I. *cpeC* was detected in 165 of the 168 strains and thus was widely conserved across cluster 5 regardless of the presence of PE-I genes (Figs. 2 and S2). The remaining three strains lacking *cpeC* had draft genomes at the contig or scaffold level (Fig. S2 and Dataset S1), suggesting that the absence of *cpeC* might be due either to genuine gene loss or to incomplete genome assemblies. In the genome of every PT1 strain, *cpeC* is the only rod linker gene (Figs. 2 and S2). Altogether, these observations suggest that PC-only rods in PT1 strains are assembled through CpeC.

### 2. CpeC mediates PC-PC linkage in a PT1 strain Cyanobium sp. NIES-981

To determine whether CpeC is actually a component of PBS rods of PT1 strains, PBSs were isolated from a PT1 strain *Cyanobium* sp. NIES-981 possessing three *cpeC* genes (Dataset S1). We identified two distinct blue-colored bands after sucrose gradient ultracentrifugation (Fig. 3A) and these PBS fractions were recovered for further analyses. In the lower fraction, an absorption peak of PC at 627 nm was observed (Fig. 3B), and 77 K fluorescence emission spectrum exhibited a peak at 681 nm (Fig. 3C) derived from APC of the hemidiscoidal PBS (Hirose et al. 2019). These spectroscopic characteristics indicate that the lower fraction contained intact hemidiscoidal PBSs with functional PC-only rods that efficiently transferred excitation energy from PC to the APC core. Sodium dodecyl sulfate-polyacrylamide gel electrophoresis (SDS-PAGE) and liquid chromatography-tandem mass spectrometry (LC-MS/MS) analysis revealed that the lower fraction contained all three CpeC proteins (SBO42783.1, SBO43494.1 and SBO43498.1) as well as the rod-core linker, CpcG (SBO44740.1) (Fig. 3D). These results show that *Cyanobium* sp. NIES-981 harbors a PE-I-lacking hemidiscoidal PBS containing three CpeCs and one CpcG. The upper fraction (Fig. 3A) also showed the absorption peak of PC (Fig. S3A) but exhibited a fluorescence emission peak around 655 nm (Fig. S3B), which is characteristic of dissociated PC discs from the APC core (Marquardt et al. 1997).

**Figure 3.**
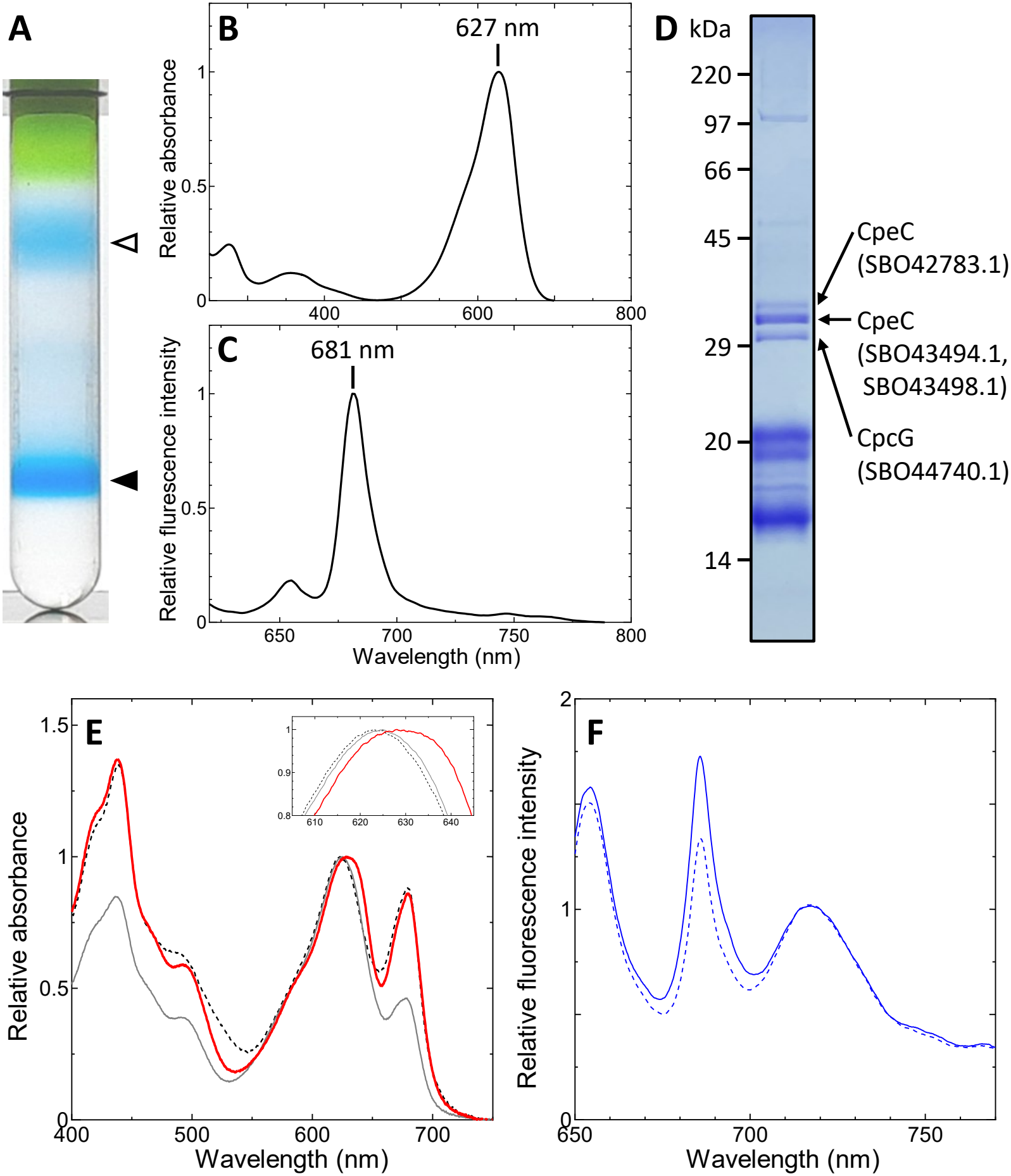
Spectroscopic characterization and protein composition of the isolated PBSs and cells of *Cyanobium* sp. NIES-981. (A) Isolation of PBSs from *Cyanobium* sp. NIES-981 with sucrose gradient ultracentrifugation. The major PBS fractions, indicated with black and white arrowheads, were collected. (B) Absorption spectrum and (C) 77 K fluorescence emission spectrum with PC excitation at 610 nm of the lower fraction shown by the black arrowhead in the panel (A). (D) Proteins in the lower fraction were separated by SDS-PAGE and stained with Coomassie Brilliant Blue. The assignment of proteins included in each band corresponding to linker polypeptides is shown in the right. (E) Absorption spectra of cyanobacterial cells. Red solid line, *Cyanobium* sp. NIES-981; black dashed line, *Synechocystis* sp. PCC 6803; gray solid line, *Synechococcus elongatus* PCC 7942. Each spectrum was normalized at the PC-absorption peak around 625 nm. An inset highlights the PC-absorption peak. (F) 77 K fluorescence emission spectra with PC excitation at 610 nm in *Cyanobium* sp. NIES-981 cells. Solid line, growth light-acclimated cells; dashed line, dark-acclimated cells. Each fluorescence spectrum was normalized at the PSI fluorescence peak around 725 nm.

We performed spectroscopic analysis of *Cyanobium* sp. NIES-981 cells to gain further insight into the functionality of its PBS. The absorption peak of PC in *Cyanobium* sp. NIES-981 (628 nm) shifted to a longer wavelength compared to those in *Synechocystis* sp. PCC 6803 (623 nm) and *Synechococcus elongatus* PCC 7942 (625 nm) containing typical PBSs with CpcC-associated PC (Fig. 3E). This observation suggests that the use of CpeC instead of CpcC for connecting PC units may alter the absorption profiles of PBSs in *Cyanobium* sp. NIES-981. Fluorescence emission peaks derived from photosystem II (PSII; around 685 nm) and photosystem I (PSI; around 720 nm) were observed with PC excitation at 77 K in *Cyanobium* sp. NIES-981 (Fig. 3F), indicating that excitation energy was normally transferred from CpeC-associated PC to both PSII and PSI. The ratio of PSII/PSI fluorescence of light-acclimated cell was higher than that of dark-acclimated cells (Fig. 3F). This might reflect the change in energy allocation between the two photosystems by the movement of PBS in response to change in light environments, a process known as state transition (Mullineaux and Allen 1986; Mullineaux et al. 1997).

### 3. CpeC proteins in cluster 5 comprise three phylogenetically distinct clades

To gain insights into the evolution of CpeC in cluster 5, we performed a phylogenetic analysis of CpeC proteins from cluster 5 together with those from 977 non-cluster 5 cyanobacterial strains (Dataset S2). CpeC proteins from cluster 5 formed a distinct clade (Fig. 4A, highlighted in yellow) and were further subdivided into three well-supported clades, I, II, and III (ultrafast bootstrap support values >95%). CpeC proteins belonging to these clades are hereafter referred to as CpeCI, CpeCII, and CpeCIII, respectively.

**Figure 4.**
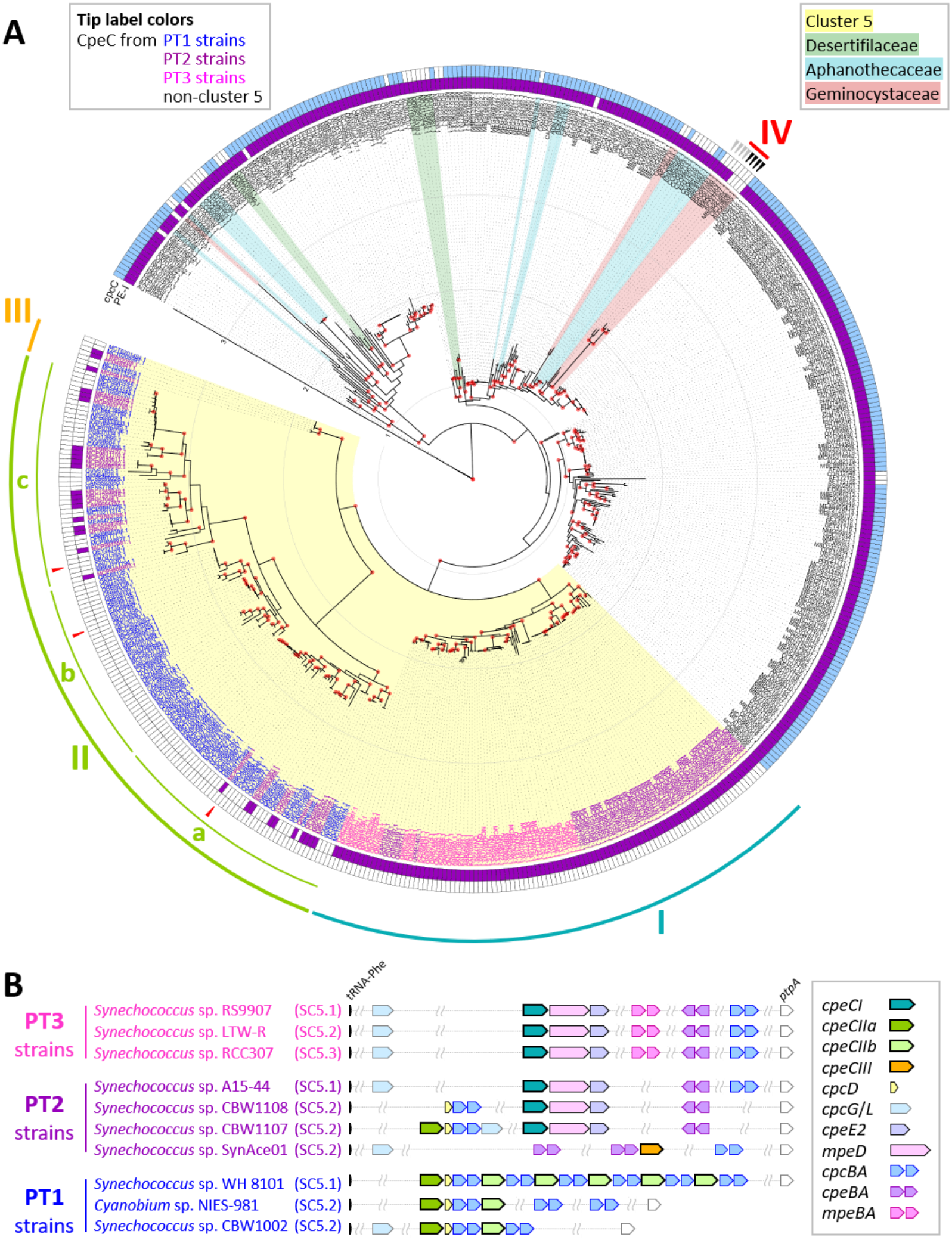
Phylogenetic analysis of CpeC. (A) Maximum-likelihood tree of CpeC sequences, including 241 sequences from cluster 5 (tip labels in blue, PT1; purple, PT2; pink, PT3) and 302 sequences from non-cluster 5 (tip labels in black). Red dots indicate ultrafast bootstrap support values of >95%. Clades containing CpeC from cluster 5 (yellow), the families Desertifilaceae (green), Aphanothecaceae (light blue), and Geminocystaceae (red) are highlighted. The positions of clades of CpeCI, CpeCII and CpeCIII in cluster 5 and CpeCIV in the family Geminocystaceae are indicated with Roman numerals and those of three subclades of CpeCII are indicated with lower case letters around the tree. The presence (filled squares) or absence (open squares) of *cpcC* and PE-I (defined by the presence of both *cpeA* and *cpeB*) in strains carrying each CpeC sequence is indicated around the tree. The positions of CpeC sequences from *Cyanobium* sp. NIES-981 (red), *Cyanobacterium* strains lacking both *cpcC* and PE-I (black), and *Geminocystis* strains lacking *cpcC* (gray) were indicated by arrowheads. (B) Schematic representation of the genomic organization of PBS linker and subunit genes within the PBS rod region of representative PT1, PT2, and PT3 strains. Only genes listed in the inset are shown, and all other genes are omitted for clarity.

Genes encoding CpeCI were found in PT2 and PT3 strains, but not in PT1 strains (Fig. S4). In PT2 and PT3 genomes, *cpeCI* was located upstream of *mpeD* and *cpeE2* within the “PBS rod region” which is flanked by phenylalanine-tRNA (tRNA-Phe) and *ptpA* encoding a putative tyrosine phosphatase (Fig. 4B; Six et al. 2007; Grébert et al. 2022). The observed co-occurrence of *cpeCI* and PE-I genes suggests that CpeCI functions as the PE-I-associated linker, connecting between PE-I discs or between PE-I and PC.

The CpeCII clade consisted predominantly of PT1 strain-derived CpeC previously regarded as CpcC and was characterized by a relatively long branch length (Fig. 4A). Genes encoding CpeCII were present in both PT1 and PT2 strains, but absent from PT3 strains (Fig. S4). The CpeCII clade was further divided into three subclades, IIa, IIb, and IIc (Fig. 4A), whose members are hereafter referred to as CpeCIIa, CpeCIIb, and CpeCIIc, respectively. These groups could also be distinguished by their genomic organization (Fig. 4B). *cpeCIIa* was present in both PT1 and PT2 strains (Fig. S4) and was located within the PBS rod region in the arrangement *cpeCIIa*-*cpcD*-*cpcBA* (Fig. 4B). In contrast, *cpeCIIb* was restricted to PT1 strains (Fig. S4) and was located downstream of the *cpeCIIa*-*cpcD*-*cpcBA* locus (Fig. 4B). In some PT1 strains such as *Synechococcus* sp. WH 8101, the *cpeCIIb*-*cpcBA* unit was duplicated and arranged in tandem. These observations suggest that *cpeCIIb* arose through duplication of *cpeCIIa* together with the adjacent *cpcBA* operon, which may have increased PC production and facilitated additional PC disc stacking in these PT1 strains. *cpeCIIc*, which had a longer branch length than *cpeCIIa* and *cpeCIIb*, was located outside the PBS rod region in both PT1 and PT2 strains. It encoded a larger protein (Fig. 3D) containing an insertion of approximately 40 amino acids between the PBS linker domain and the CpcD-like domain (PF01383). Notably, more than half of the examined PT1 strains carried all three types of *cpeCII* (Fig. S4). The three CpeC proteins, SBO43494.1, SBO43498.1, and SBO42783.1, detected in PBS isolated from *Cyanobium* sp. NIES-981 (Fig. 3D), belonged to subclades IIa, IIb, and IIc, respectively (Fig. 4A, red arrowheads), suggesting that all three types of CpeCII proteins can mediate PC-PC linkage. These CpeCII subtypes may function at distinct positions within PC-only rods, like the CpcC homologs CpcC1 and CpcC2 in *Synechocystis* sp. PCC 6803 (Domínguez-Martín et al. 2022).

Genes encoding CpeCIII were found in only four PT1 strains and three PT2 strains (Fig. S4). Interestingly, six of the seven strains harboring *cpeCIII* were isolated from saline or freshwater lakes in Antarctica (Dataset S1). *cpeCIII* was located downstream of the *cpeBA* operon within the PBS rod region in PT2 strains (Fig. 4B), whereas its genomic location could not be determined in PT1 strains because of incomplete genome assemblies. All four PT1 strains harboring *cpeCIII* lacked *cpeCII* that was present in the remaining PT1 strains (Fig. S4). Likewise, all three PT2 strains harboring *cpeCIII* lacked the *cpeCI*-*mpeD*-*cpeE2* locus that was present in the remaining PT2 strains (Fig. S2). Therefore, CpeCIII may functionally replace CpeCII in PT1 strains and CpeCI in PT2 strains.

PBS rod linkers connect two adjacent phycobiliprotein discs by inserting their N-terminal PBS linker domain into the central cavity of one (αβ)_6_ disc, and the C-terminal CpcD-liker domain into that of the other (Domínguez-Martín et al. 2022). We compared the amino acid sequences of these domains to examine whether CpeCII is more similar to the canonical PC-associated linker CpcC than CpeCI or CpeC of non-cluster 5 (Fig. S5). Several amino acid residues in the PBS linker domain (Fig. S5A, highlighted in red boxes) and three-amino-acid deletion in the CpcD-liker domain (Fig. S5B, highlighted in yellow) were identified as the characteristics shared by CpeCII and CpcC. These features in CpeCII may have contributed to the shift in linkage target from PE-I to PC.

### 4. Functional diversification of CpeC for PC linkage is not restricted to cluster 5

To investigate whether functional diversification of CpeC for PC linkage also occurred outside cluster 5, we screened 977 non-cluster 5 cyanobacterial strains (Dataset S2). Among 880 strains harboring *cpcBA* encoding PC, 28 strains lacked *cpcC* encoding the canonical PC-associated linker (Table S1). Among the families containing these 28 strains, Desertifilaceae, Aphanothecaceae, and Geminocystaceae exhibited significantly higher frequencies of *cpcC* loss (60.0%, 47.1%, and 34.8%, respectively) than the average frequency among PC-harboring non-cluster 5 cyanobacteria (3.2%; Table S2). Notably, even when only complete genomes were considered, 33.3% of the family Geminocystaceae strains lacked *cpcC* (Table S2).

All but one of the 22 *cpcC*-lacking strains from the families Desertifilaceae, Aphanothecaceae, and Geminocystaceae harbored *cpeC* (Table S1). Unlike CpeC sequences from cluster 5, those from these families were distributed across multiple clades rather than forming family-specific clades in the phylogenetic tree (Fig. 4A). It is noteworthy that four *cpcC*-lacking *Cyanobacterium* strains within family Geminocystaceae (Table S1) possessed CpeC sequences that belonged to a long-branch clade (Fig. 4A, black arrowheads). These *Cyanobacterium* strains lacked PE-I (Fig. 4A and Table S1) and this CpeC was the sole rod linker detected in all four strains, suggesting that it mediates PC-PC linkage. We designated this long-branch clade as clade IV (Fig. 4A; ultrafast bootstrap support values >95%), and CpeC proteins belonging to this clade as CpeCIV. The amino acid features characteristic of CpcC and CpeCII (Fig. S5) were not observed in CpeCIV (Fig. S6). In these strains of Geminocystaceae, CpeC proteins may have functionally diversified for PC-PC linkage through sequence changes distinct from those in cluster 5 CpeCII.

## Discussion

In this study, we identified a lineage-wide feature of cluster 5 cyanobacteria in which *cpeC* was retained whereas *cpcC* was absent regardless of the phycobiliprotein composition of PBS rod (Figs. 2 and S2). CpeC proteins were incorporated into PBSs with PC-only rods in the PT1 strain *Cyanobium* sp. NIES-981 (Fig. 3), providing evidence of PC-PC linkage by CpeC. Phylogenetic analysis suggested that the PE-I-associated linker CpeCI functionally diversified to give rise to CpeCII for PC-PC linkage (Fig. 4), thereby compensating for the lack of the canonical PC-associated linker CpcC in cluster 5.

Our analyses revealed that the rod linkers previously annotated as CpcC in PT1 strains (Six et al. 2007; Grébert et al. 2022) are actually CpeCII (Fig. 4A), demonstrating the complete absence of *cpcC* throughout cluster 5 (Fig. S2). Because *Synechococcus elongatus* retains *cpcC* (Fig. 2), it was likely lost in the common ancestor of cluster 5 (indicated by circled 1 in Fig. 5). The common ancestor of cluster 5 is thought to have acquired both PE-I and PE-II after diverging from *Synechococcus elongatus* lineage (Everroad and Wood 2006; Sánchez-Baracaldo et al. 2019). Taking these notions into consideration, a plausible explanation for the loss of *cpcC* is that the acquisition of PE-I and PE-II decreased the requirement for stacking PC discs and the selective pressure to retain *cpcC*. Avoidance of unnecessary stacking of PC discs may have contributed to better allocation of cellular protein resources.

**Figure 5.**
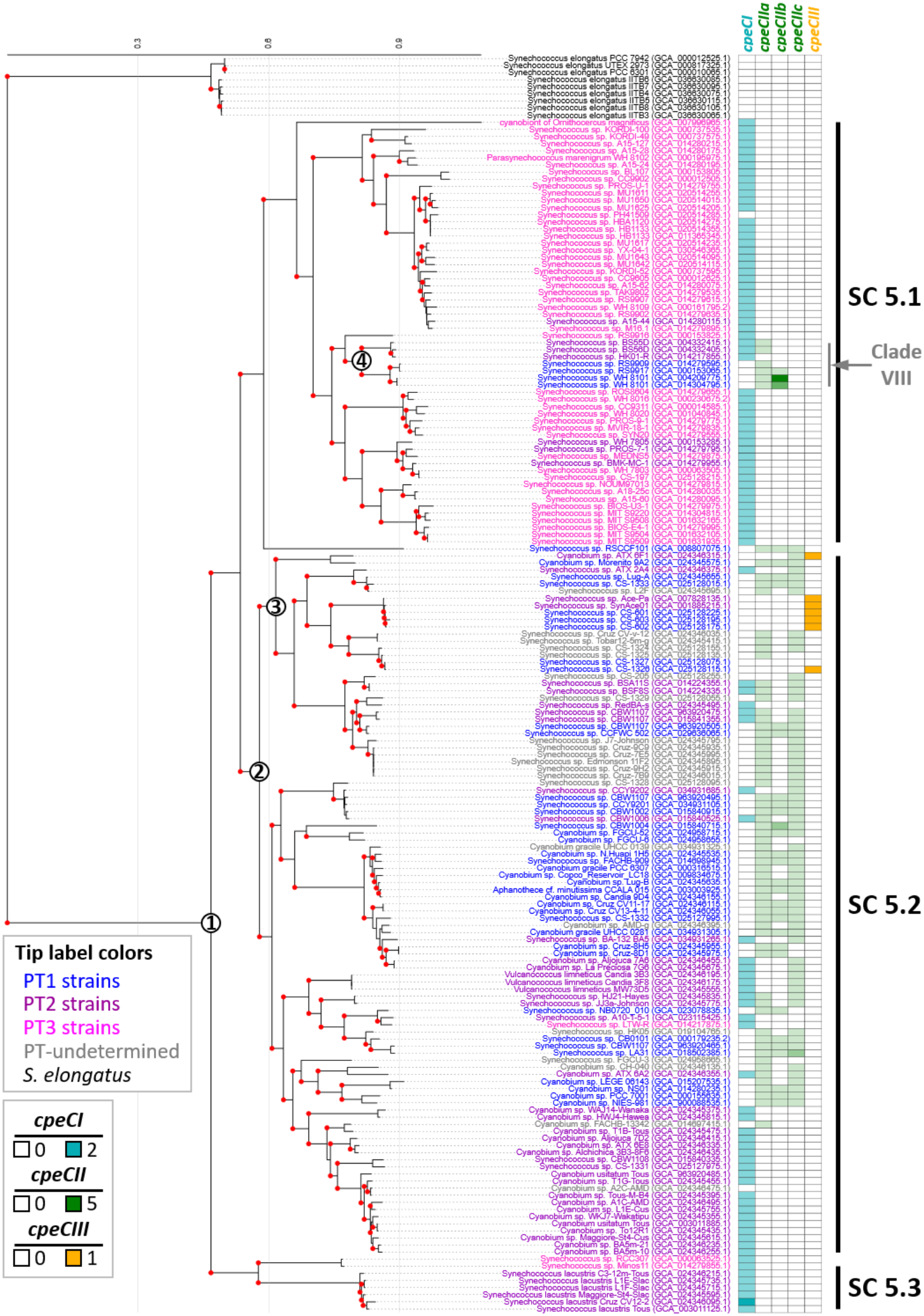
Distribution of the *cpeCI, cpeCII*, and *cpeCIII* genes in the species tree of cluster 5. Maximum-likelihood species tree of 168 cluster 5 cyanobacterial strains (tip labels in blue, PT1; purple, PT2; pink, PT3) and their close relative *Synechococcus elongatus* (tip labels in black) was constructed by concatenating 400 conserved proteins. Red dots indicate ultrafast bootstrap support values of >95%. Cluster 5 cyanobacterial strains with undetermined pigment type due to incomplete genome assemblies are shown in gray. The heatmap to the right of the tree indicates the copy number of genes encoding each type of CpeC in each genome. Circled numbers indicate inferred ancestral nodes corresponding to the common ancestors of cluster 5 (circled 1), of SC 5.2 (circled 2), of the *cpeCIII*-containing clade within SC 5.2 (circled 3), and of clade VIII within SC 5.1 (circled 4).

To gain further insights into the evolutionary history of CpeC diversification in cluster 5, we examined the distribution of genes encoding each type of CpeC across the species tree of cluster 5 (Fig. 5). Cluster 5 is divided into three major lineages, designated sub-clusters (SCs) 5.1, 5.2, and 5.3 (Dufresne et al. 2008). As clearly observed in the colors of the strain names in Fig. 5, SCs 5.1 and 5.3 are composed predominantly of PT2 and PT3 strains, whereas SC 5.2 consists mainly of PT1 and PT2 strains, consistent with previous reports (Wang et al. 2022). This distribution of PTs was well-correlated to that of *cpeC* types across the three SCs (Fig. 5). *cpeCI* was widely distributed across SCs 5.1 and 5.3, whereas its distribution in SC 5.2 was more scattered. *cpeCII* was widely distributed in SC 5.2, whereas its distribution in SC 5.1 was restricted to clade VIII (Dufresne et al. 2008) and no *cpeCII* was found in SC 5.3. The distribution of *cpeCIII* was even more restricted, being confined to a specific clade within SC 5.2. Since *cpeCI* is the only *cpeC* type broadly distributed across cluster 5, it may be the direct descendant of the ancestral *cpeC* acquired in the common ancestor of cluster 5 (circled 1 in Fig. 5). Then, *cpeCII* and *cpeCIII* likely arose through gene duplication of *cpeCI* in the common ancestors of SC 5.2 (circled 2 in Fig. 5) and in the *cpeCIII*-containing clade within SC 5.2 (circled 3 in Fig. 5), respectively. With respect to clade VIII within SC 5.1, a previous study (Doré et al. 2020) proposed horizontal transfer of a set of genes from a SC 5.2-like strain to the common ancestor of this clade (circled 4 in Fig. 5). *cpeCII* may likewise have been acquired through this horizontal transfer event.

Most cluster 5 cyanobacterial strains harbor only a single type of CpeC corresponding to their pigment type (Fig. S4), suggesting that the descendants of the common ancestor of SC 5.2 likely selected adequate CpeC type according to the phycobiliprotein composition of their PBS rods. In PT1 strains, *cpeCI* was lost together with other PE-I- and PE-II-associated genes after the emergence of *cpeCII*. In contrast, *Synechococcus* sp. LTW-R, the PT3 strain belonging to SC 5.2 (Fig. 5; Doré et al. 2022), retained *cpeCI* and lost *cpeCII* probably due to unnecessity of stacking PC discs for this strain. Most PT2 strains retained only *cpeCI*, whereas some of them retained both *cpeCI* and *cpeCII* (Fig. S4). The retention of both *cpeCI* and *cpeCII* in these strains may reflect a requirement for CpeCII-mediated stacking of multiple PC discs beneath the PE-I discs. The retention of CpeCIII appears to be closely linked to geographic factors rather than the pigment types, as six of the seven strains harboring CpeCIII were isolated from lakes in Antarctica (Dataset S1).

Open-ocean environments are inhabited predominantly by strains belonging to SCs 5.1 and 5.3 (Farrant et al. 2016; Cabello-Yeves et al. 2017, 2018), whereas coastal environments are inhabited mainly by strains belonging to SC 5.2 and clade VIII of SC 5.1 (Chen et al. 2006; Dufresne et al. 2008; Xia et al. 2017). The common ancestor of cluster 5, which is inferred to have possess PE-II (Everroad and Wood 2006; Sánchez-Baracaldo et al. 2019), is likely to have inhabited blue-light-dominated environments such as the open ocean. It has been proposed that the extant PT1 and PT2 strains have arisen through the evolutionary loss of PE-I and/or PE-II from the common ancestor of cluster 5 (Everroad and Wood 2006). Such transitions in phycobiliprotein composition were likely associated with the habitat expansion from low-turbidity, blue-light-dominated waters such as the open ocean into more turbid, red-light-dominated waters such as coastal areas and even to freshwater environments such as eutrophic lakes. In this context, it is noteworthy that the emergence of PT1 strains was restricted to the *cpeCII*-harboring lineage, namely the coastal SC 5.2 and clade VIII of SC 5.1 (Fig. 5). These observations clearly show that emergence of *cpeCII* was crucial for the transition from PE-I/PE-II-containing to PC-only PBS rods, thereby enabling expansion into red-light-dominated environments (Fig. 6). During the selection process for the adequate CpeC type according to the phycobiliprotein composition, PT1 strains lost CpeCI together with PE-I and PE-II, while retaining CpeCII for PC-PC linkage. Further gene duplication and probable functional diversification of CpeCII occurred together with gene duplication of *cpcBA* to secure the necessary amount of PC to form PC-only rods. Such evolution of CpeCII in response to the change in the phycobiliprotein composition may promote the expansion of PT1 strains to red-light-dominated environments. The functional diversification of CpeC accompanying the loss of CpcC is not restricted to cluster 5, as some strains belonging to the family Geminocystaceae also lack CpcC and possess CpeCIV (Fig. 4A), which is inferred to function in PC linkage. Members of the family Geminocystaceae are distributed across diverse environments worldwide (Tuji et al. 2021; Strunecký et al. 2022). Likewise, the *cpcC*-lacking Geminocystaceae strains were isolated from a wide range of habitats, including freshwater, marine, highly alkaline, and hypersaline environments (Dataset S2), suggesting that loss of *cpcC* is not restricted to a particular environmental condition. Among the 23 Geminocystaceae strains examined, all four PE-I-harboring strains lacked *cpcC*, three of which had complete genome assemblies (Table S1). This observation suggests that, as proposed for cluster 5, acquisition of PE-I may have decreased the requirement for stacking of PC discs and thereby facilitated the loss of CpcC.

**Figure 6.**
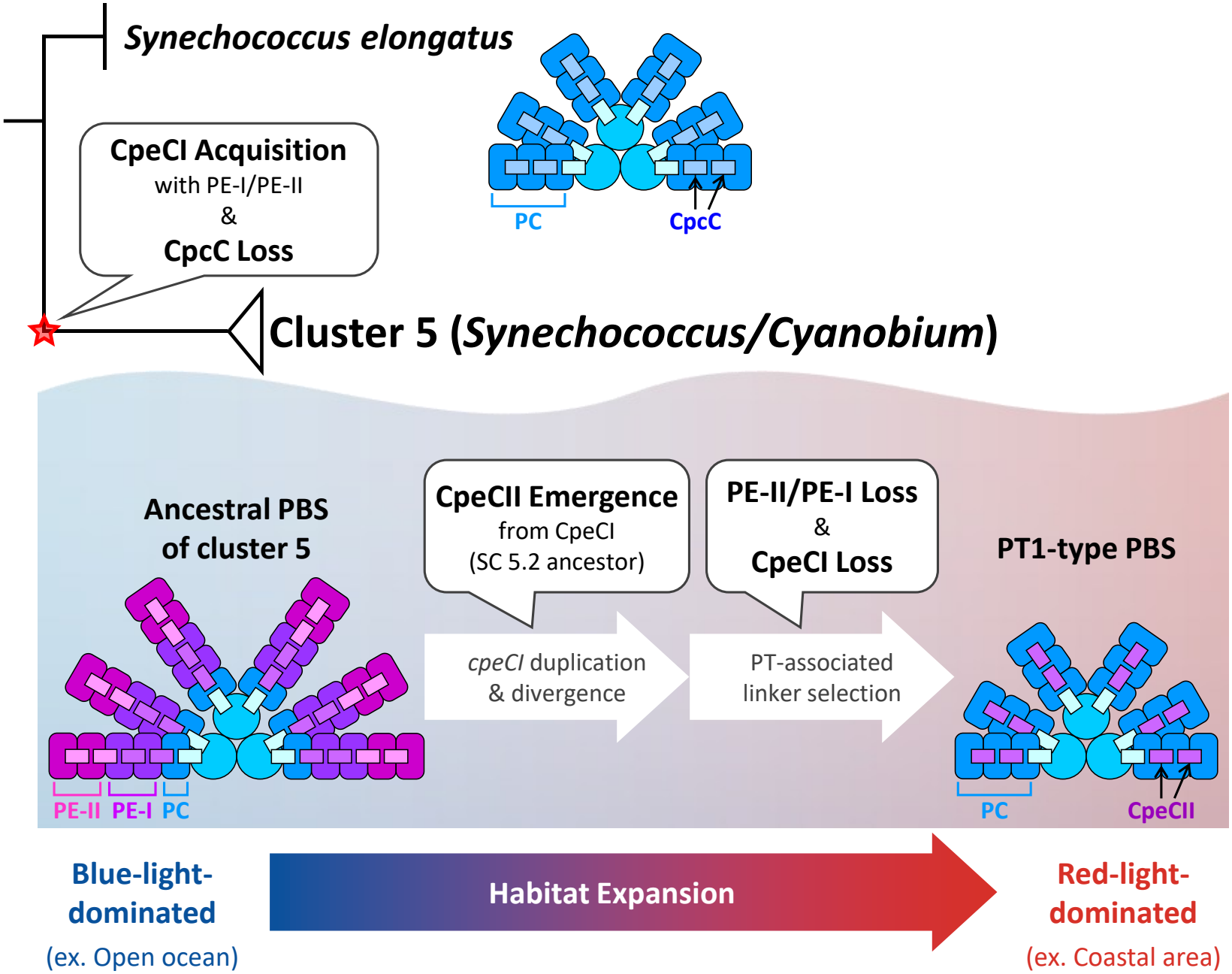
Proposed evolutionary scenario for habitat expansion driven by functional diversification of CpeC in cluster 5. After divergence from the *Synechococcus elongatus* lineage, the common ancestor of cluster 5 (circled 1 in Fig. 5) is proposed to have acquired CpeCI together with PE-I- and PE-II and subsequently lost CpcC. This ancestor is thought to have inhabited blue-light-dominated environment. In the common ancestor of SC 5.2 (circled 2 in Fig. 5), gene duplication and divergence of the ancestral CpeCI likely gave rise to CpeCII. Descendants of the common ancestor of SC 5.2 likely selected the adequate CpeC type according to the phycobiliprotein composition of their PBS rods. Extant PT1 strains lost CpeCI together with PE-I and PE-II, while retaining CpeCII for PC-PC linkage. This selection of CpeCII to assemble PC-only PBS rods may promote the expansion of cluster 5 from blue-light-dominated to red-light-dominated environments.

It is worth noting that clade IV of the CpeC phylogeny contained one of the two CpeC proteins of *Geminocystis* sp. NIES-3708 and *Geminocystis* sp. NIES-3709 (Fig. 4A, gray arrowheads). These *Geminocystis* strains exhibit type II chromatic acclimation, characterized by a substantial decrease of PE-I and the formation of PC-rich PBSs under red light (Hirose et al. 2017). These *cpcC*-lacking *Geminocystis* strains may use another CpeC outside clade IV for stacking PE-I discs under green light, and use CpeCIV for stacking PC discs under red light. Thus, it can be said that functional diversification of CpeC in cluster 5 likely promoted adaptation to diverse light environments during lineage diversification, whereas that in Geminocystaceae may lead to the acquaintance of the ability of chromatic acclimation in individual strains. Our findings demonstrate that the functional diversification of CpeC was the true driving force behind the adaptation of cyanobacteria to diverse light environments.

## Materials and Methods

### Cyanobacterial proteome dataset preparation

Amino acid sequences predicted from cyanobacterial genomes (protein FASTA files of translated CDS, denoted as *.faa) were downloaded from the NCBI GenBank database. Genome completeness and contamination were estimated using CheckM2 v1.0.2 (Chklovski et al. 2023), with the protein FASTA files as input. Only proteomes with completeness > 90% and contamination < 3% were retained. Proteomes derived from metagenome-assembled genomes (MAGs) were excluded. The resulting proteome dataset was used for downstream analyses.

### Phylogenetic analysis

To identify target proteins, HMMER was used to scan the filtered proteomes against Pfam profile HMMs PF00427 (phycobilisome linker proteins) and PF00502 (phycobiliproteins), with an E-value cutoff of 1e-2 (Eddy 2011; Mistry et al. 2021). Sequences with hits meeting this cutoff were extracted and then clustered using CD-HIT v4.8.1 (Fu et al. 2012). Multiple sequence alignments of centroid sequences together with representative reference sequences were constructed using MAFFT v7.525 (Katoh et al. 2002). Maximum-likelihood phylogenetic trees were inferred with IQ-TREE v2.3.6 (Minh et al. 2020), and the best-fit substitution model was selected using ModelFinder Plus (Kalyaanamoorthy et al. 2017). Branch support was assessed using the ultrafast bootstrap approximation (UFBoot2) with 1,000 replicates, as implemented in IQ-TREE (Hoang et al. 2018).

For phylogenomic tree reconstruction, concatenated alignments were generated using PhyloPhlAn v3.1.68, with its default database of 400 universal marker proteins (Asnicar et al. 2020). Maximum-likelihood phylogenomic trees were inferred using IQ-TREE v2.3.6, following the same procedure described above.

### Strains and growth conditions

*Cyanobium* sp. NIES-981 was grown at 20°C in ESM medium purchased from the National Institute of Environmental Studies (NIES), Japan, for 5-8 days. *Synechocystis* sp. PCC 6803 and *Synechococcus elongatus* PCC 7942 were grown at 30°C in BG11 medium buffered with 20 mM HEPES-NaOH (pH 7.0) for 2 days. Cell cultures were bubbled with air under continuous illumination of warm white LEDs at 20 μmol photons m^-2^ s^-1^ using Multi-Cultivator MC 1000-OD-MIX (Photon System Instruments, Brno, Czech Republic). The optical density at 730 nm of cell cultures was measured with a spectrophotometer (UV-1800; Shimadzu Corporation, Kyoto, Japan). *Cyanobium* sp. NIES-981 was obtained from the NIES.

### Isolation of PBSs and spectral analyses of the isolated PBSs

PBSs were isolated from *Cyanobium* sp. NIES-981 cells at an optical density at 730 nm of around 1. A 60-mL culture was centrifuged at 8,000 rpm for 3 min. The cell pellets were washed and resuspended with 2 mL of 0.7 M potassium phosphate (pH 7.0). The cells were lysed by 100 cycles of ultrasonic disruption on ice (1 sec on and 2 sec off) using an ultrasonic disruptor (Branson Digital Sonifier SFX 250; Emerson Electric, St. Louis, MO, USA). All subsequent procedures were performed at room temperature. Triton X-100 (10 μL) and 10% (w/v) n-dodecyl-β-D-maltoside (DDM; 50 μL) were added to 940 μL of the cell lysate, followed by incubation with rotation for 30 min in the dark. The lysate was centrifuged at 21,600 × g for 5 min, and the resulting supernatant (800 μL) was loaded onto a 5-30% (w/v) linear sucrose density gradient in 0.7 M potassium phosphate buffer (pH 7.0), followed by centrifugation at 288,000 × g for 4 h at 20°C in a SW41 Ti rotor (Beckman Coulter, Brea, CA, USA). Blue-colored fractions were collected from the top of the gradient using a micro syringe equipped with an L-shaped needle. The PBS fractions were precipitated by addition of 1.8 M potassium phosphate buffer (pH 7.0), and centrifuged at 21,600 × g for 10 min. The resulting precipitates were resuspended in 0.7 M potassium phosphate buffer (pH 7.0) containing 0.1% (w/v) DDM. Absorption spectra of the isolated PBSs were measured with a spectrophotometer (V-650; JASCO). Fluorescence emission spectra at 77 K were measured with a fluorescence spectrometer (FP-8300; JASCO, Tokyo, Japan) with a low temperature attachment (PMU-830; JASCO).

### SDS–PAGE and LC–MS/MS analyses

The amounts of proteins in each PBS fraction were normalized at the PC-absorption peak at 620 nm. Proteins were incubated with 20% (v/v) trichloroacetic acid on ice for 1 h, and precipitated by centrifugation at 21,600 × g for 10 min at 4°C. The pellets were washed once with 10% (v/v) trichloroacetic acid and twice with acetone, followed by resuspension in SDS sample buffer (EzApply, AE-1430; ATTO, Tokyo, Japan). The samples were incubated at 95°C for 5 min, and then separated on a 15% acrylamide gel. The gel was stained with the Coomassie Brilliant Blue (EzStain AQua, AE-1340; ATTO). Each gel band corresponding to the molecular weight of the rod linker proteins was cut out using disposable razors. In-gel trypsin digestion and LC-MS/MS analysis were performed by Japan Proteomics Inc. The gels were reduced with 100 mM of DTT and alkylated with 100 mM iodoacetamide. After washing, the gels were incubated with trypsin overnight at 30°C. The recovered peptides were desalted by Ziptip C18 (Merck) and analyzed on a nanoLC/MS/MS system (DiNa HPLC system, KYA TECH Corporation/QSTAR XL, Applied Biosystems). Mass spectra were acquired using Mascot software (Matrix Science) against the RefSeq protein database of *Cyanobium* sp. NIES-981 (GCF_900088535.1).

### Spectral analyses of cyanobacterial cells

Cell suspensions were adjusted to an optical density at 730 nm of 0.2 and absorption spectra were measured with a spectrophotometer (V-650; JASCO) equipped with an integrating sphere (ISV-722; JASCO). For measurement of fluorescence emission spectra, cell suspensions were adjusted to a chlorophyll concentration of 2 μg mL^-1^. The chlorophyll concentration of the cell suspensions was determined as described in Grimme and Boardman (1972). Prior to the measurements, the cells were incubated for 10 min at room temperature either in the dark or under growth light (20 μmol photons m^-2^ s^-1^). Fluorescence emission spectra of cyanobacterial cells were measured at 77 K with a fluorescence spectrometer (FP-8500; JASCO) with a low temperature attachment (PU-830; JASCO) as described in Ogawa et al. (2013).

## Acknowledgements

We are grateful to Prof. Kintake Sonoike for kindly providing access to a fluorescence spectrometer. This study is supported by the Japan Society for the Promotion of Science KAKENHI (grant numbers 23H04962 to YHih and YHir).

## Author contributions

Conceptualization, TO and YHih; Investigation, TO, SK and YHir; Writing - original draft preparation, TO and YHih; Writing - review and editing, SK and YHir; Funding acquisition, YHir and YHih. All authors reviewed the results and approved the final version of the manuscript.

