## Supporting Information for "Evolutionary diversification of the phycoerythrin-I-associated linker facilitates cyanobacterial light adaptation"

Yukako Hihara, hihara@mail.saitama-u.ac.jp


**This PDF file includes:**

- Figures S1 to S6
- Tables S1 to S2
- Legends for Datasets S1 to S2
- SI References

**Other supporting materials for this manuscript include the following:**

- Datasets S1 to S2

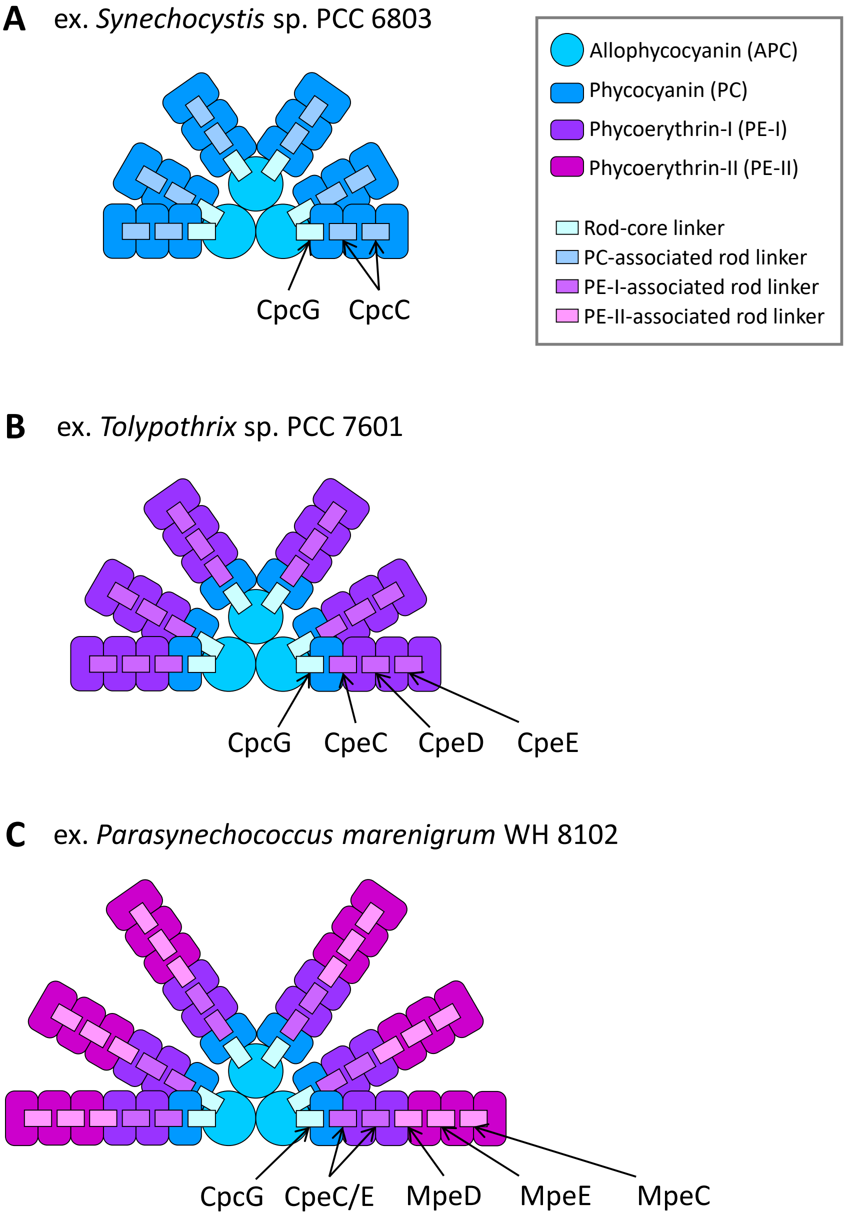


**Figure S1.** Schematic diagrams showing the composition of hemi-discoidal PBSs in cyanobacteria. The locations of linker proteins are indicated in the PBS rods (A) composed of only PC from *Synechocystis* sp. PCC 6803 (Domínguez-Martín et al. 2022), (B) composed of PC and PE-I from *Tolypothrix* sp. PCC 7601 (Pérez-Gómez et al. 2012), (C) composed of PC, PE-I and PE-II from *Parasynechococcus marenigrum* WH 8102 (Six et al. 2005).

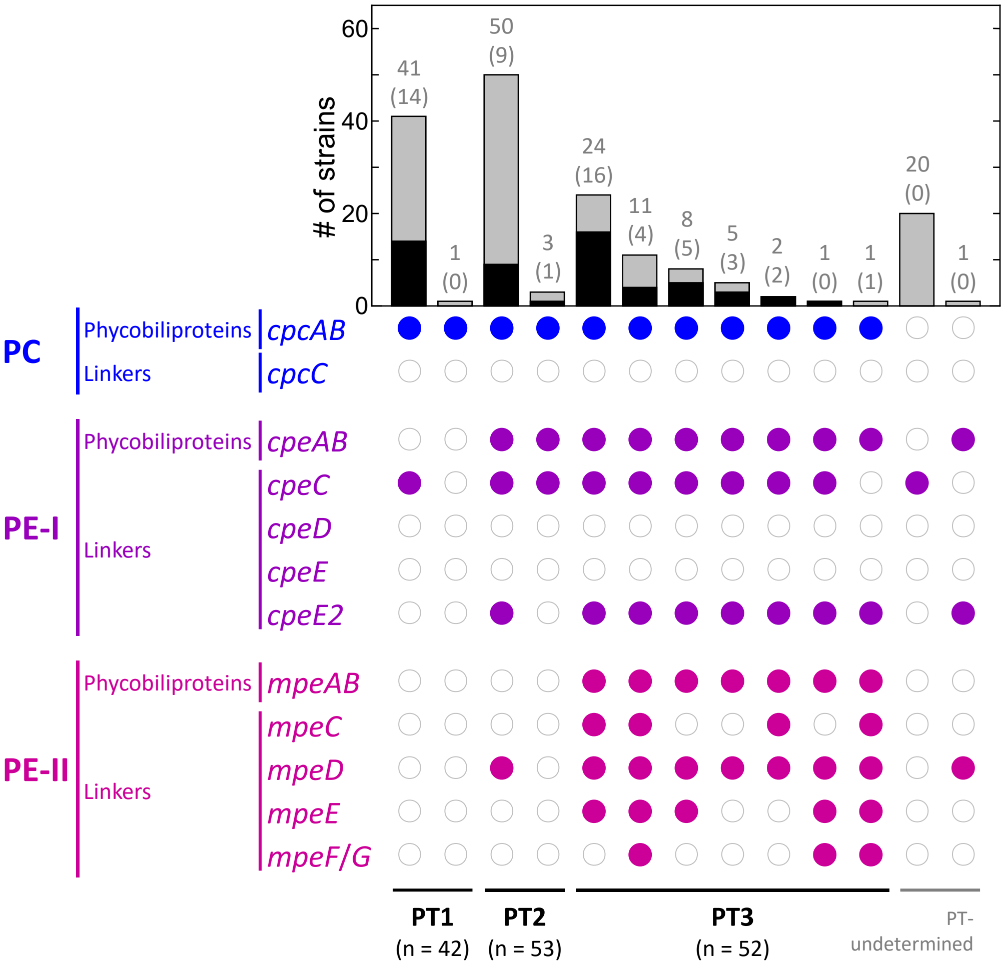


**Figure S2.** The co-occurrence of the genes encoding phycobiliproteins and their cognate linker proteins in 168 cyanobacterial strains of cluster 5. Closed and open circles represent the presence and absence of each gene, respectively. Black and gray bars represent the strains with the complete and draft genome assemblies, respectively. Numbers above the bars indicate the total number of strains, with the number of strains possessing complete genome assemblies shown in parentheses.

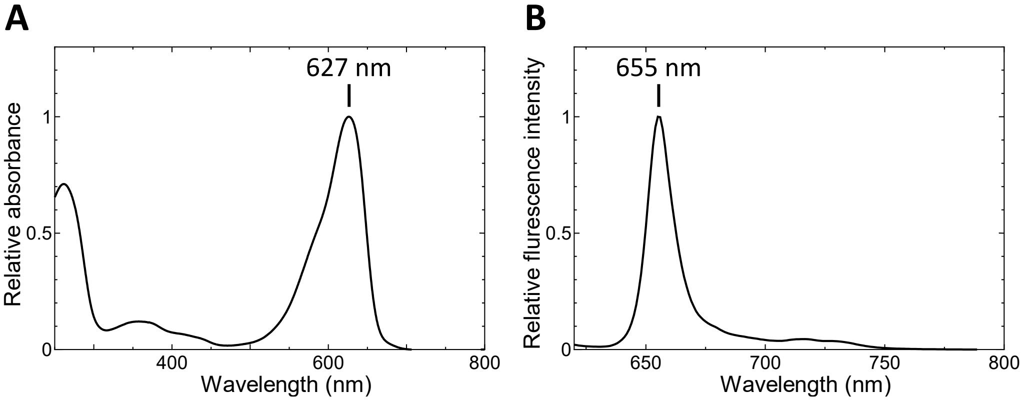


**Figure S3.** Spectroscopic characterization of PBSs contained in the upper fraction indicated with a white arrowhead in Fig. 3A. (A) Absorption spectrum and (B) 77 K fluorescence emission spectrum with PC excitation at 610 nm.

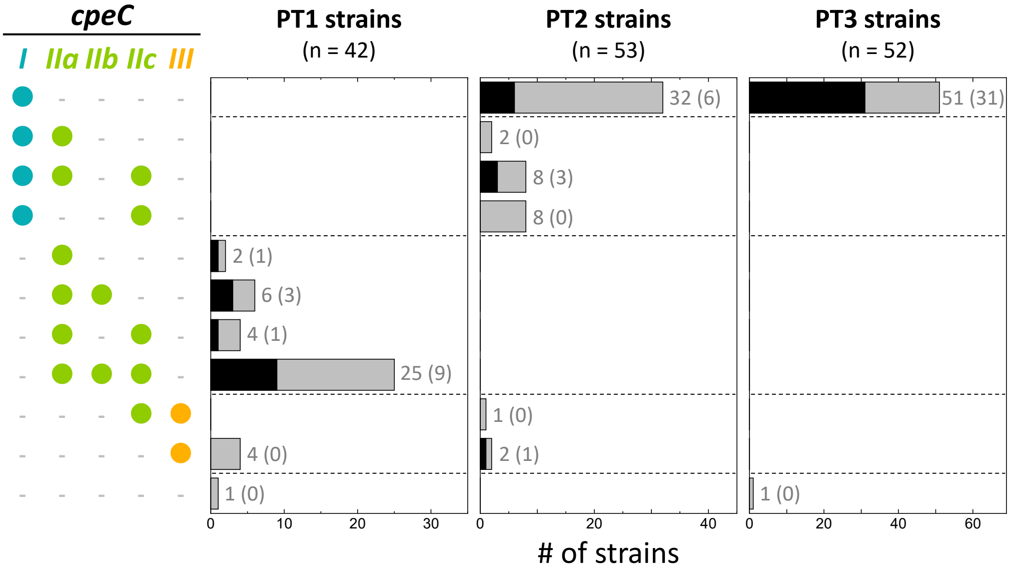


**Figure S4.** Distribution of the *cpeCI*, *cpeCII*, and *cpeCIII* genes among strains with different pigment types in cluster 5. Closed and open circles represent the presence and absence of each *cpeC* gene type, respectively. Black and gray bars indicate strains with complete and draft genome assemblies, respectively. Numbers to the right of the bars indicate the total number of strains, with the number of strains possessing complete genome assemblies shown in parentheses.

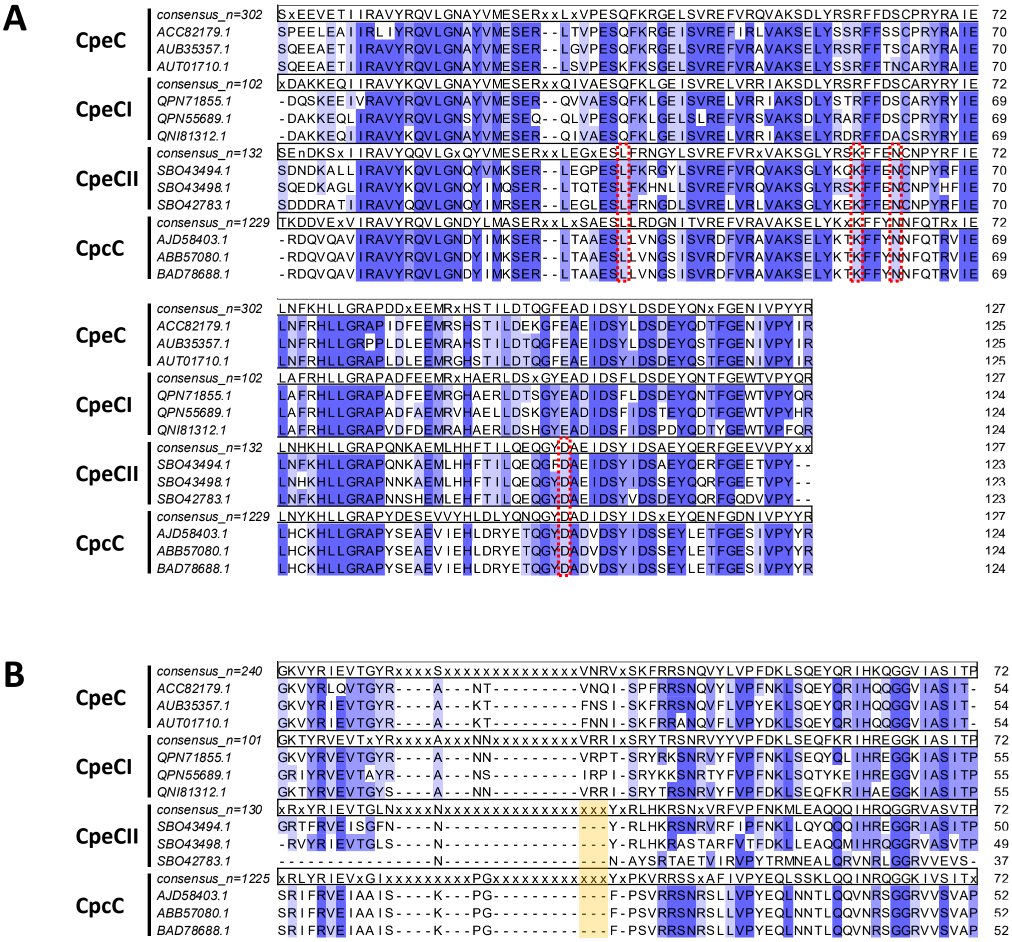



**Figure S5.** Comparison of the amino acid sequences of the PBS linker domain (A) and the CpcD-like domain (B) of CpeC and CpcC. Consensus and representative sequences of CpeCI and CpeCII in cluster 5, and CpeC and CpcC in non-cluster 5 are shown. Amino acid residues conserved between CpeCII and CpcC and a region commonly deleted in both proteins are highlighted in red boxes and yellow, respectively. CpeC and CpcC sequences shown in the alignment were derived from the following strains: non-cluster 5 CpeC: ACC82179.1 (*Nostoc punctiforme* PCC 73102), AUB35357.1 (*Nostoc flagelliforme* CCNUN1), AUT01710.1 (*Nostoc* sp. CENA543); CpeCI: QPN71855.1 (*Synechococcus* sp. CBW1108), QPN55689.1 (*Synechococcus* sp. CBW1107), QNI81312.1 (*Synechococcus* sp. RS9907); CpeCII: SBO43494.1, SBO43498.1, SBO42783.1 (*Cyanobium* sp. NIES-981); CpcC: AJD58403.1 (*Synechococcus elongatus* UTEX 2973), ABB57080.1 (*Synechococcus elongatus* PCC 7942), BAD78688.1 (*Synechococcus elongatus* PCC 6301).

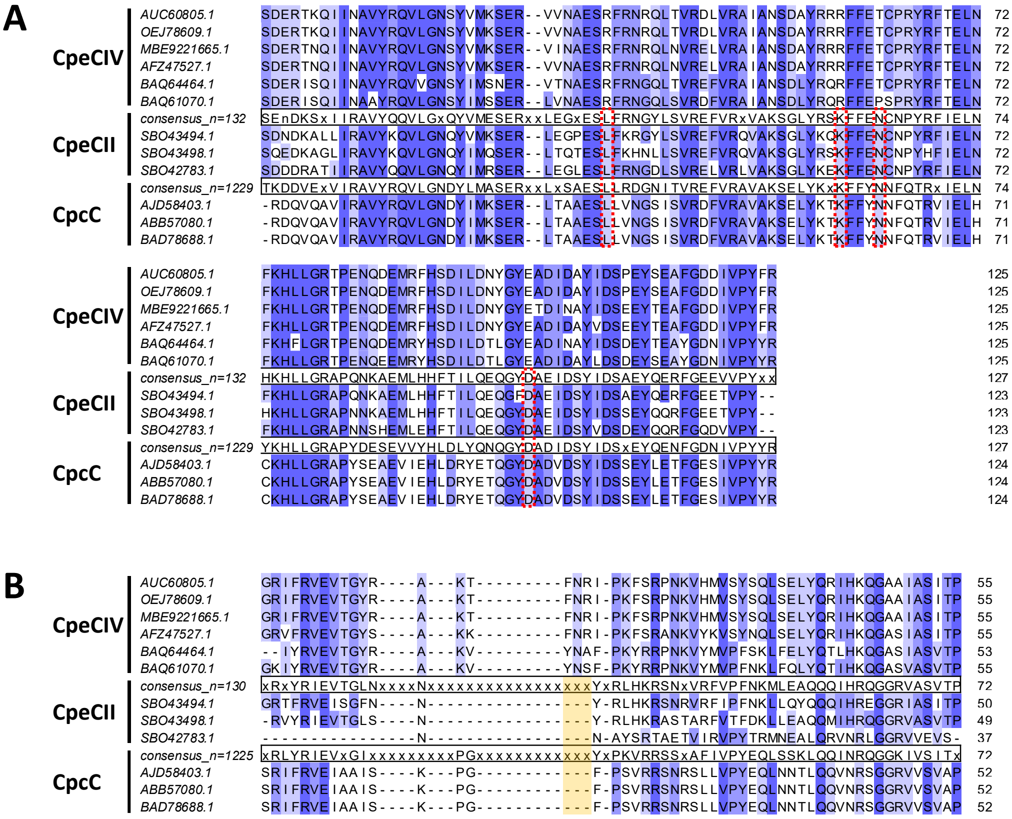


**Figure S6.** Comparison of the amino acid sequences of the PBS linker domain (A) and the CpcD-like domain (B) of CpeCIV, CpeCII, and CpcC. All six identified CpeCIV sequences are shown together with consensus and representative sequences of CpeCII and CpcC, as presented in Fig. S5. Amino acid residues conserved between CpeCII and CpcC and a region commonly deleted in both proteins (Fig. S5) are highlighted in red boxes and yellow, respectively. CpeCIV sequences shown in the alignment were derived from the following strains: AUC60805.1 (*Cyanobacterium* sp. HL-69), OEJ78609.1 (*Cyanobacterium* sp. IPPAS B-1200), MBE9221665.1 (*Cyanobacterium stanieri* LEGE 03274), AFZ47527.1 (*Cyanobacterium stanieri* PCC 7202), BAQ64464.1 (*Geminocystis* sp. NIES-3709), and BAQ61070.1 (*Geminocystis* sp. NIES-3708).

**Table S1.** List of non-cluster 5 cyanobacteria possessing PC but lacking *cpcC*, and the copy number of their PBS rod linker genes.

| **Family** | **Genome ID** | **Name** | ***cpeC*** | ***cpeD*** | ***cpeE*** |
| --- | --- | --- | --- | --- | --- |
| Desertifilaceae | GCA_030068455.1 | *Roseofilum casamattae* BLCC-M143 | 2 | 2 | 0 |
| | GCA_001890975.1 | *Roseofilum reptotaenium* AO1-A | 2 | 1 | 1 |
| | GCA_028330985.1 | *Roseofilum reptotaenium* CS-1145 | 2 | 1 | 1 |
| | GCA_030068475.1 | *Roseofilum acuticapitatum* BLCC-M154 | 1 | 1 | 0 |
| | GCA_030068505.1 | *Roseofilum capinflatum* BLCC-M114 | 1 | 1 | 0 |
| | GCA_030068445.1 | *Roseofilum halophilum* BLCC-M91 | 1 | 1 | 0 |
| Aphanothecaceae | GCA_000235665.2 | *Crocosphaera watsonii* WH 0003 | 3 | 1 | 1 |
| | GCA_001050835.1 | *Crocosphaera watsonii* WH 0005 | 3 | 1 | 3 |
| | GCA_001039615.1 | *Crocosphaera watsonii* WH 0401 | 2 | 1 | 1 |
| | GCA_001039635.1 | *Crocosphaera watsonii* WH 0402 | 2 | 1 | 1 |
| | GCA_000167195.1 | *Crocosphaera watsonii* WH 8501 | 2 | 1 | 2 |
| | GCA_001039555.1 | *Crocosphaera watsonii* WH 8502 | 2 | 1 | 2 |
| | GCA_000473895.1 | *Rubidibacter lacunae* KORDI 51-2 | 1 | 1 | 1 |
| | GCA_000169335.1 | *Crocosphaera chwakensis* CCY0110 | 0 | 0 | 0 |
| Geminocystaceae | GCA_000316605.1[*] | *Leptolyngbya* sp. PCC 7376 | 2 | 1 | 2 |
| | GCA_001548095.1[*] | *Geminocystis* sp. NIES-3708 | 2 | 0 | 1 |
| | GCA_001548115.1[*] | *Geminocystis* sp. NIES-3709 | 2 | 1 | 1 |
| | GCA_002813895.1[*] | *Cyanobacterium* sp. HL-69[†] | 1 | 0 | 0 |
| | GCA_000317655.1[*] | *Cyanobacterium stanieri* PCC 7202[†] | 1 | 0 | 0 |
| | GCA_001904615.1 | *Limnothrix rosea* IAM M-220 | 1 | 1 | 1 |
| | GCA_001747005.1 | *Cyanobacterium* sp. IPPAS B-1200[†] | 1 | 0 | 0 |
| | GCA_015207825.1 | *Cyanobacterium stanieri* LEGE 03274[†] | 1 | 0 | 0 |
| Thalassoporaceae | GCA_000317065.1[*] | *Pseudanabaena* sp. PCC 7367 | 3 | 0 | 1 |
| Coleofasciculaceae | GCA_000211815.1 | *Moorena producens* 3L | 2 | 1 | 2 |
| | GCA_001942475.1 | *Moorena producens* 3L | 2 | 1 | 2 |
| Microcoleaceae | GCA_003838195.1 | *Okeania hirsuta* | 1 | 0 | 2 |
| | GCA_003838225.1 | *Okeania hirsuta* | 1 | 0 | 2 |
| Nostocaceae | GCA_000613065.1 | *Richelia intracellularis* | 1 | 0 | 1 |

[*] Genome assembly at complete level.

[†] PE-I-lacking strains.

**Table S2.** Frequency of *cpcC* loss among PC-possessing non-cluster 5 cyanobacteria.

| **Order** | **Family** | **Total strains**[†] | | ***cpcC*-lacking strains**[†] | | **%*cpcC*-lacking**[†] | |
|---|---|---|---|---|---|---|---|
| Desertifilales | Desertifilaceae | 10 | (0) | 6 | (0) | 60.0[*] | (-) |
| Chroococcales | Aphanothecaceae | 17 | (4) | 8 | (0) | 47.1[*] | (0.0) |
| Chroococcales | Geminocystaceae | 23 | (15) | 8 | (5) | 34.8[*] | (33.3) |
| Pseudanabaenales | Thalassoporaceae | 1 | (1) | 1 | (1) | 100.0[*] | (100.0) |
| Coleofasciculales | Coleofasciculaceae | 20 | (3) | 2 | (0) | 10.0 | (0.0) |
| Oscillatoriales | Microcoleaceae | 101 | (8) | 2 | (0) | 2.0 | (0.0) |
| Nostocales | Nostocaceae | 137 | (29) | 1 | (0) | 0.7 | (0.0) |
| | Others | 571 | (128) | 0 | (0) | 0.0 | (0.0) |
| | Total | 880 | (188) | 28 | (6) | 3.2 | (3.2) |

[*]Significantly higher frequency of *cpcC* loss than that observed among all PC-possessing non-cluster 5 cyanobacteria ($p < 0.01$, Fisher's exact test).

[†]Values obtained from the strains with complete genome assemblies are shown in parentheses.

**Dataset S1 (separate file).** Examined strains of cluster 5 cyanobacteria

**Dataset S2 (separate file).** Examined strains of non-cluster 5 cyanobacteria
